# Guanosine and its related molecules are identified as inducers of cellular senescence

**DOI:** 10.64898/2026.12.27.776576

**Authors:** Noriko Kanto, Kazuki Nakajima, Naoyuki Taniguchi, Yuki Ohkawa

## Abstract

Cellular senescence is a complex phenotype. It can be induced by DNA damage caused by irradiation, DNA replication of inhibitory drugs, oxidative stress, and oncogenic RAS-induced aberrant proliferative stress. However, other physiological bioactive substances that also induce cellular senescence have not been well identified. In this study, we found that the nucleotide sugar GDP-Fucose, along with guanosine and other guanosine-containing nucleotides such as GTP, GDP, and GMP, all significantly induce cellular senescence in multiple types of cancer cells. Exogenous GDP-Fucose decreases intracellular ATP levels, enhances RAS-ERK signaling, and upregulates factors of the senescence-associated secretary phenotype. In addition, treatment with GDP-Fucose also suppressed tumor growth in a mouse xenograft model. Herein, we describe how free GDP is generated from GDP-Fucose via the enzymatic activity of FUT8 (α1,6-fucosyltransferase) in the extracellular region. Moreover, GDP, guanosine-containing nucleotides, and guanosine itself are potentially incorporated into cells via equilibrative nucleoside transporters. Our data suggest that exogenous GDP-Fucose, guanosine-containing nucleotides, and guanosine are novel bioactive substances that induce cellular senescence.

## Introduction

Cellular senescence is currently recognized as a multifaceted phenotype that is defined not only by proliferative arrest but also by the replicative senescence associated with telomere shortening, persistent activation of responses to DNA damage, induction of cell-cycle inhibitors such as p16 and p21, and secretion of the senescence-associated secretory phenotypes (SASP) such as inflammatory cytokines and growth factors (1). Well-known inducers of cellular senescence include DNA damage caused by low-dose irradiation (2), treatment with drugs such as doxorubicin (3), oxidative stress generated by brief exposure to hydrogen peroxide (H_2_O_2_) (4), and aberrant proliferative signaling driven by oncogenic RAS activation (5). Since these stimuli consistently induce cellular senescence, they are widely used as experimental models in this field of research. However, since these models depend on strong exogenous or non-physiological stressors, it is difficult to directly relate them to the aging processes that occur physiologically in organisms and tissues. To understand the determination of organismal aging, it is necessary to identify novel bioactive substances that induce cellular senescence and to elucidate their action mechanisms.

On the other hand, nucleotide sugars are essential sources for the biosynthesis of glycans (6–8). There are a total of nine types of nucleotide sugars in mammals, and they are classified into three types based on the type of nucleotide: uridine, guanosine, or cytidine (9). These nucleotide sugars are generally found inside cells, particularly in the endoplasmic reticulum (ER) and the Golgi apparatus where glycans are synthesized. The dynamics of nucleotide sugars are diverse because each glycosyltransferase requires a different type of nucleotide sugar as a donor substrate. For example, for the biosynthesis and modification of *N*-glycans such as that of glycosyltransferase, α1,6-fucosyltranserase (FUT8) is involved in the generation of a core fucose structure in the lumen of the Golgi apparatus (10, 11). FUT8 requires GDP (guanosine diphosphate)-Fucose as a donor substrate, and it catalyzes transferal of the fucose moiety to the innermost *N*-acetylglucosamine (GlcNAc) residue of *N*-glycan. By functioning as a donor substrate for FUT8, GDP-Fucose is transferred into the lumen of the Golgi apparatus from the cytosol via a specific transporter (GDP-Fucose transporter) (12, 13). As described here, the role of nucleotide sugars as donor substrates for glycosyltransferases is well known. However, other biological aspects of nucleotide sugars have not been extensively investigated to date.

Given this background, the present study was focused on examining how cells behave following exposure to various types of nucleotide sugars, and we found that GDP-Fucose strongly induces cellular senescence. The data show that GDP-Fucose enhances RAS-ERK signaling, causes DNA damage, and induces the expression of Senescence-associated secretary phenotype (SASP) factors. The report is the first to describe a non-canonical molecular aspect of nucleotide sugars and also is the first to identify GDP-Fucose and other guanosine-related molecules as novel bioactive substances that induce cellular senescence.

## Materials and methods

### Cells and cell culture

Human lung cancer cell line A549 cells, human cervical cell line HeLa cells, and human pancreatic cell line Panc-1 cells were obtained from the RIKEN BioResource Research Center (Tsukuba, Japan). Human glioblastoma cell line U251-MG was obtained from the JCRB Cell Bank (Japanese Collection of Research Bioresources Cell Bank) (Osaka, Japan). Human pancreatic cell line BxPC3 cells were obtained from the ATCC (American Type Culture Collection) (Manassas, VA). Cells were cultured in DMEM (FUJIFILM Wako Pure Chemical Corporation, Osaka, Japan), RPMI-1640 (FUJIFILM Wako), or EMEM (FUJIFILM Wako) supplemented with 10% (v/v) fetal bovine serum and 1% (v/v) Pen Strep (Thermo Fisher Scientific, Waltham, MA) at 37℃ under 5% CO_2_.

### Cell viability assay

Cells (2 × 10^3^) were plated onto 96-well plates (AGC TECHNO GLASS Co., Ltd., Yoshida-cho, Shizuoka, Japan) with or without GDP-Fucose (TOYOBO, CO., LTD., Osaka, Japan), GDP-Mannose (TOYOBO), UDP-Galactose (TOYOBO), GTP (FUJIFILM Wako), GDP (FUJIFILM Wako), GMP [Tokyo chemical Industry Co., Ltd. (TCI), Tokyo, Japan], guanosine (TCI), adenosine (FUJIFILM Wako), dipyridamole (TCI), chlorpromazine (FUJIFILM Wako), methyl-β-cyclodextrin (MβCD) (FUJIFILM Wako), and 5-(N-ethyl-N-isoprophyl)amiloride (EIPA) [Selleck Chemicals (Selleckchem), Houston, TX]. Following incubation for indicated days, cell viability was measured using a CellTiter-Glo™ Luminescent Cell Viability Assay Kit (Promega, Madison, WI) by following the manufacturer’s protocol. The luminescent values were measured using a plate reader, Infinite M Plex (TECAN, Männedorf, Switzerland).

### Cell-growth assay with crystal violet

Cells (2 × 10^3^) were plated onto 96-well plates (AGC TECHNO GLASS Co., Ltd.) with or without GDP-Fucose (TOYOBO, CO., LTD.). Following incubation for 3 days, the cells were fixed with 4% (w/v) paraformaldehyde (FUJIFILM Wako) in PBS for 15 min at room temperature. After washing 3 times with PBS, cells were stained with crystal violet (FUJIFILM Wako) (5 mg/ml in ethanol) for 10 min at room temperature. The resultant cells were washed with water, dried, and photographed using the ChemiDoc™ MP Imaging System (BioRad Laboratories, Hercules, CA). In addition, the cells were lysed with 2% (w/v) sodium dodecyl sulfate (SDS) (FUJIFILM Wako), and the absorbance of the resultant solution at 550 nm was measured using a plate reader, Infinite M Plex.

### Dead cell analysis

Cells (3 × 10^5^) were plated onto a 6-well plate (AGC TECHNO GLASS) with or without GDP-Fucose. Following incubation for 3 days, the cells were detached via trypsinization and stained with an anti-Annexin V antibody labeled with fluorescein and propidium iodide via use of the MEBCYTO Apoptosis Kit (MEDICAL & BIOLOGICAL LABORATORIES CO., LTD., Tokyo, Japan) by following the manufacturer’s protocol. The stained cells were analyzed using the BD FACSCalibur™ (BD Biosciences, Franklin Lakes, NJ).

### Cell-cycle analysis

The cells were cultured for 3 days and then detached via trypsinization, and were then washed once with culture media. The cells were additionally washed once with ice-cold PBS and they were stained with FITC-conjugated Annexin V and propidium iodide (PI) by following the manufacturer’s protocol (MEBCYTO Apoptosis Kit, MBL, Tokyo, Japan). The stained cells were analyzed using FACSCalibur™.

### β-galactosidase activity assay

Cells were cultured with or without GDP-Fucose for 10 days and then washed twice with PBS. The cells were fixed with 4% (w/v) paraformaldehyde (FUJIFILM Wako) in PBS for 15 min at room temperature. After washing the cells 3 times with PBS, they were incubated with a staining solution that included 1 mg/ml X-gal (5-bromo-4-chloro-3-indolyl-β-D-galactoside) (FUJIFILM Wako) in N,N’-dimethylformamide (FUJIFILM Wako), 5 mM K_4_Fe(CN)_6_ (FUJIFILM Wako), 5 mM K_3_Fe(CN)_6_ (FUJIFILM Wako), and 1 mM MgCl_2_ (FUJIFILM Wako). After incubation overnight at 37℃, the resultant cells were washed with PBS and photographed via fluorescence microscopy, BZ-X710 (KEYENCE CORPORATION, Osaka, Japan).

### Preparation of cell lysate and Western blotting

Cells were washed three times with ice-cold PBS and lysed with cell lysis buffer (1% NP-40 in TBS) that included protease inhibitors (Roche, Basel, Switzerland) and PhosSTOP™ phosphatase inhibitor (Roche). The lysates were sonicated briefly and then centrifuged at 15,000 g and 4℃ for 5 min to remove any insoluble materials. The protein concentration of the lysate was determined using a BCA protein assay kit (BioRad Laboratories, Hercules, CA). Twenty to fifty µg of total proteins were separated via SDS-PAGE using 10 to 15% (w/v) acrylamide gels. Following transferal onto a nitrocellulose membrane (Merck Millipore, Burlington, MA), the membrane was blocked with 5% (w/v) skim milk (Nakalai tesque, Inc., Kyoto, Japan) in TBST [0.1% (v/v) Tween20 in TBS)]. The membrane was then incubated with an anti-phosphorylated AKT antibody (Ser473) (Cell Signaling Technology Inc., Danvers, MA), an anti-AKT antibody (Cell Signaling Technology Inc.), an anti-phosphorylated ERKs antibody (Thr202/Tyr204) (Cell Signaling Technology Inc.), an anti-ERKs antibody (Cell Signaling Technology Inc.), an anti-phosphorylated histone H2A.X antibody (Ser139) (Merck Millipore), an anti-Bcl-2 antibody (Santa Cruz Biotechnology, Inc., Dallas, TX), an anti-p21 antibody (Cell Signaling Technology Inc.), an anti-p16 antibody (Cell Signaling Technology Inc.), an anti-Lamin B1 antibody (BioLegend, Inc., San Diego, CA), or an anti-GAPDH antibody (Merck Millipore). After being washed 4 times with TBST, the membrane was also incubated with an anti-rabbit or -mouse IgG labeled with horseradish peroxidase (GE Healthcare, Chicago, IL). To visualize the bands, the membrane was analyzed using Amersham™ ECL™ Prime Western Blotting Detection Reagents (GE Healthcare) and the ChemiDoc™ MP Imaging System.

### Pulldown of the GTP-bound active form of RAS

Cell lysates containing 200 µg of total protein were incubated with Raf-1 RBD Agarose Beads (Cell Biolabs, Inc., San Diego, CA) overnight under rotation. The beads were then washed 4 times with cell lysis buffer and diluted in sample buffer [50 mM Tris (pH6.8), 2% (w/v) SDS, 2.5% (v/v) 2-mercaptoethanol, and 9% (v/v) glycerol] and heated at 95℃ for 5 min. A portion of the resultant samples was analyzed via Western blotting using an anti-RAS antibody (GeneTex, Irvine, CA).

### Immunocytochemistry

Glass-bottom dishes (IWAKI Co., Ltd., Tokyo, Japan) were incubated with 50 µg/ml of poly-D-lysine in PBS at room temperature for 15 min. The dishes were washed twice with PBS and the cells (1 × 10^5^ or 3 × 10^5^) were seeded onto these pre-coated dishes with or without 1 mM of GDP-Fucose. Following incubation for 3 days, the cells were washed with PBS and incubated with 4% (w/v) paraformaldehyde in PBS at room temperature for 10 min. Cells were additionally incubated with 0.1% TritonX-100 in PBS for 10 min for permeabilization. Cells were blocked with 2.5% BSA in PBS, and were then incubated with an anti-phospho-ERKs antibody (Cell Signaling Technology, Danvers, MA), an anti-GM130 antibody (BD, Franklin Lakes, NJ), or an anti-GDP-Fucose transporter (SLC35C1) (Novus Biological, Centennial, CO). Cells were additionally incubated with either Alexa488 or Alexa594 conjugated secondary antibodies (Thermo Fisher Scientific) and counter stained with DAPI (DOJINDO, Kumamoto, Japan). The stained cells were observed using the confocal microscopes, FLUOVIEW FV10i (Olympus, Tokyo, Japan) and LSM900 (ZEISS, Oberkochen, Germany).

### Gene expression analysis via RNA sequencing

Cells were incubated with or without GDP-Fucose and then total RNAs were extracted from the cells using an RNeasy^®^ Plus Mini Kit (Qiagen, Hilden, Germany) by following the manufacturer’s protocol. Genomic DNA was removed by using a column inside the kit. Following a quality check, an mRNA library was prepared using TruSeq stranded mRNA (Illumina, Inc., San Diego, CA), and the gene-expression profiles were analyzed using NavaSeq X (Illumina, Inc.). The sequencing analysis was outsourced to an external company, TOKAI Biotechnologies (Minoh-shi, Osaka, Japan). The online web tool g:Profiler was used to search gene ontology (GO) annotations for biological processes, to search the Kyoto Encyclopedia of Genes and Genomes (KEGG) for pathway analysis, and to perform Reactome pathway analysis (14). Analysis involved comparing the buffer control with the top 620 upregulated genes (log_2_Fc >2) and the top 481 downregulated genes (log_2_FC<-2) in the GDP-Fucose-treated cells.

### Gene expression analysis via reverse transcription-quantitative polymerase chain reaction (RT-qPCR)

Cells were cultured either with or without GDP-Fucose for 10 days, and then the RNeasy^®^ Mini Kit (Qiagen) was used to extract RNAs from the cells by following the manufacturer’s protocol. Reverse transcription was also performed using SuperScript IV^®^ Reverse Transcriptase (Invitrogen, Waltham, MA) and dT (20) primer by following the manufacturer’s protocol. Real-time PCR was performed using the THUNDERBIRD^®^ Next SYBR^®^ qPCR Mix (TOYOBO, Shiga, Japan) with analysis using either the Step One Real-Time PCR System or the QuantStudio 5 qPCR system (Applied Biosystems, Waltham, MA). The primers used in this study are listed in Supplementary Table S7.

### Xenograft mouse model and treatment with GDP-Fucose

Cells were harvested and re-suspended in serum-free culture medium. One hundred µl cell suspensions made up of 1×10^6^ cells were mixed with equal volumes of Matrigel (CORNING, Corning, NY); then, 200 µl aliquots of the resultant cells were subcutaneously injected into the backs of male athymic nude mice (6 weeks-old, BALB/cSlc-*nu/nu*, Japan SLC, Inc., Hamamatsu, Japan). The tumor sizes were measured over time and reported based on the following dimensions: longest diameter × shortest diameter^2^/2. After reaching a tumor volume of 200 mm^2^, then 200 µl aliquots of 10 mM GDP-Fucose in PBS were intraperitoneally injected several times, as shown in Figure 5A. This animal study was approved by the local animal committee at Osaka International Cancer Institute (Approval number 26030311-1).

### Immunohistochemistry

The paraffin sections of xenograft tumor tissues (4 µm thickness) were deparaffinized and rehydrated. For antigen retrieval, the sections were immersed in 50 mM of citrate (pH 6.0) and autoclaved at 121℃ for 15 min. The resultant sections were incubated at 5% (w/w) of H_2_O_2_ for 10 min under room temperature to inhibit endogenous peroxidase activity. Then, the sections were blocked via incubation with 5% (w/v) of skim milk (Nakalai tesque, Inc.) in 0.1% (v/v) TritonX-100 (Sigma-Aldrich, Burlington, MA) in PBS. Following incubation for 1 hr at room temperature, the sections were incubated overnight either with an anti-phospho-ERKs antibody (Cell Signaling Technology) or an anti-phosphorylated histone H2A.X antibody (Ser139) (Merck Millipore) at 4℃. The next day, the sections were washed with PBS and incubated either with a biotinylated anti-rabbit IgG antibody (Vector Laboratories, Inc., Burlingame, CA) or a biotinylated anti-mouse IgG antibody (Vector Laboratories, Inc.) at room temperature for 30 min. After washing with PBS, the sections were additionally incubated using either with the VECTASTAIN ABC Standard Kit (Vector Laboratories, Inc.) or the VECTASTAIN *Elite* ABC Standard Kit (Vector Laboratories, Inc.) and then were visualized using a Liquid DAB substrate solution (Histostar™) (MEDICAL & BIOLOGICAL LABORATORIES CO., LTD., Tokyo, Japan). Following counter staining with Mayer’s hematoxylin solution, the sections were dehydrated and encapsulated with Multi Mount 220 (Matsunami Glass Ind., Ltd., Osaka, Japan). The resultant sections were observed via a microscopy, BZ-X710 (KEYENCE).

### Measurement of nucleotide sugars

Cells (4 × 10^5^) were seeded onto 6 cm culture dishes (IWAKI) and cultured overnight. The following day, the culture medium was replaced by fresh medium either with or without GDP-Fucose (1 mM). After culturing for 0, 1, 2, and 3 days, the cells were washed 3 times with ice-cold PBS and scraped with ice-cold 70% EtOH. The samples were spiked with TDP-Glc (1 nmol), which is an unnatural nucleotide sugar derivative, to normalize the recovery during preparation. Each amount of extract was centrifuged at 16,000 x g for 15 min at 4°C, and the supernatants were lyophilized. The freeze-dried samples were dissolved in 1 mL of 10 mM NH_4_HCO_3_ and purified on an Envi-Carb column as reported previously (15, 16). To measure the protein concentrations, the precipitate from each of the 70% ethanol extractions was dissolved in 2% SDS, and the protein concentrations were quantified using the Pierce BCA Protein Assay Kit (Merck Millipore).

LC-ESI-MS/MS was performed on an LCMS-8060 (Shimadzu, Kyoto, Japan) coupled with a Nexera HPLC system (Shimadzu, Kyoto, Japan) according to the procedure outlined in a previous report (17). Chromatography was performed on an Atlantis Premier BEH C18 AX column (2.1 mm i.d. x 150 mm) in mix-mode weak-anion exchange- and reversed-phase chromatographies. Two mobile phases were used: (A) water and (B) 50 mM of ammonium acetate in 50 mM of acetic acid with 5% acetonitrile. Analysis of nucleotide sugars was conducted in the multiple reaction monitoring (MRM) mode using specific precursor-product ion pairs as follows: *m/z* 588(Q1) → 442 (Q3) for GDP-Fuc; m/z 613/322 for CMP-NeuAc; *m/z* 565/323 for UDP-Gal and UDP-Glc; *m/z* 606/385 for UDP-HexNAc; *m/z* 604/442 for GDP-Man; *m/z* 579/323 for UDP-GlcA; *m/z* 563/321 for TDP-Glc; and, *m/z* 604/362 for GDP-Glc. In order to normalize the ionization efficiency, the nucleotide sugar levels were normalized against TDP-Glc, and further normalized against spiked GDP-Glc (10 pmol) prior to the LC/MS analysis. The nucleotide sugar levels were expressed as pmol/mg proteins.

### Measuring the concentrations of GDP in the cell lysate and in cell-culture supernatant

Cells were cultured either with or without GDP for 3 days and then the cell-culture supernatant was collected. Next, day, the cells were washed 3 times with ice-cold PBS and the cell lysates were prepared as described above. The concentrations of GDP in the cell lysates and supernatants were measured using the GDP-Glo™ Glycosyltransferase Assay Kit (Promega) by following the manufacturer’s protocol. The resultant luminescence values were measured using a plate reader, Infinite M Plex. The values were determined by establishing a curve for standard GDP concentrations.

### Measurement of FUT8 enzymatic activity

FUT8 activity was measured as described previously (18). Briefly, a three µl portion of the pooled human serum (Kohjin Bio, Saitama, Japan) was mixed with 5 µl of reaction buffer (0.25 M MES, pH6.2, 20 mM MnCl_2_, 0.4 M GlcNAc, 1% TritonX-100, 2 mg/ml BSA), 1 µl of 0.2 M GDP-Fucose, and 1 µl of 0.1 mM fluorescently labeled *N*-glycan substrate (GnGn-bi-Asn-PABA) (23004-s, PEPTIDE INSTITUTE, INC, Osaka, Japan). Following incubation at 37℃ for 15 h, the resultant solution was heated at 100°C for 2 min to terminate the reaction. Forty µl of water and 150 µl of ethanol were additionally added and the solution was mixed well. Following centrifugation at 21,500 g and 4℃ for 10 min, the supernatant was transferred to a new tube and dried up with a centrifugal concentrator (VC-96N, TAITEC Corp., Saitama, Japan). The resultant samples were dissolved in 50 µl of ultrapure water and analyzed via reversed-phase HPLC using Prominence (SHIMADZU Corporation, Kyoto, Japan) and TSKgel ODS-80T_M_ columns (5 μm, 0.46 × 15 cm, Tosoh Corp., Tokyo, Japan).

### Statistical analysis

All data are presented as the mean ± standard deviation (SD). To compare multiple groups, the one-way ANOVA and Dunnett’s multiple comparisons tests were performed. To compare two values, a Welch’s t test was used.

## Results

### GDP-containing nucleotide sugars induce strong cell-growth suppression

To better understand the novel biological effects of nucleotide sugars, we first analyzed cell viability in the presence of three types of nucleotide sugars: GDP (guanosine diphosphate)-Fucose, GDP-Mannose, and UDP (uridine diphosphate)-Galactose. We tested three cell lines: a human lung cancer cell line (A549 cells); a human cervical cell line (HeLa cells); and, a human glioblastoma cell line (U251-MG cells). The results showed that high concentrations (1 mM) of GDP-Fucose and GDP-Mannose significantly suppressed the cell viability of these cells, while UDP-Galactose did not (Figure 1A). We also analyzed the cell growth of A549 cells by staining them with crystal violet and found that GDP-Fucose significantly suppressed cell growth at a high concentration of 1 mM (Figure 1B). Next, we attempted to determine whether A549 cells died following incubation with GDP-Fucose. As Figure 1C shows, approximately half of the cells (44.38 %) were positive for Annexin V, which indicated that GDP-Fucose destabilized the plasma membrane and would have induced apoptosis. In addition, we analyzed the cell cycle following incubation with GDP-Fucose and found that the cell cycle was completely perturbed (Figure 1D). These data suggest that exposure to guanosine-containing nucleotide sugars, particularly GDP-Fucose, disrupts the cell cycle and suppresses cell growth. We also analyzed the *N*-glycan structures in A549 cells via lectin blotting by incubating them with GDP-Fucose and observing the slight changes in the band patterns. This indicated that the treatment with GDP-Fucose did not impact *N*-glycan biosynthesis following 3 days of incubation (Supplementary Figure S1).

**Figure 1.**
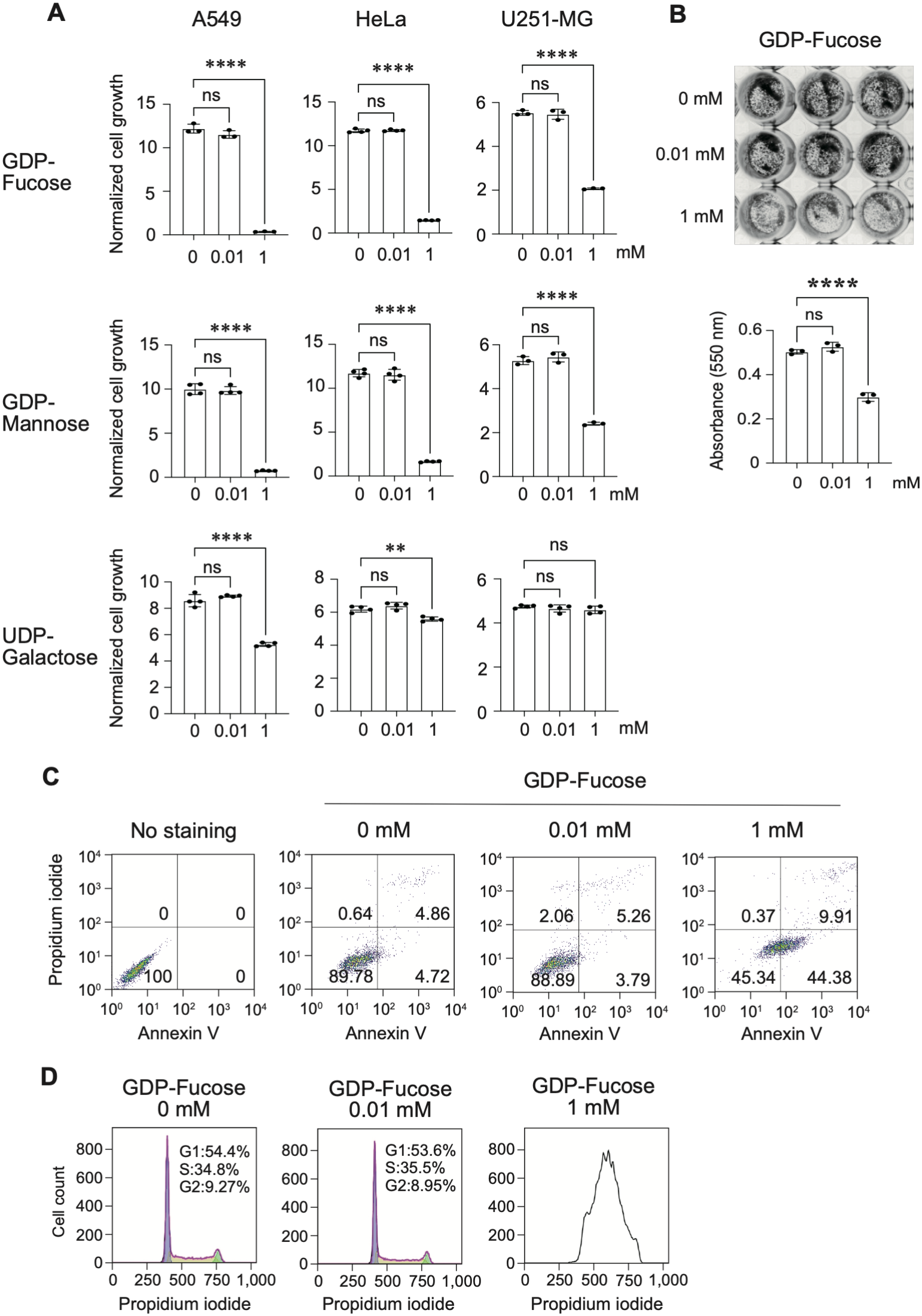
Nucleotide sugars decrease cell viability and suppress cell growth. **(A)** Cell viability assays of A549, HeLa, and U251-MG cells in either the presence or absence of nucleotide sugars in the culture media. Cells were incubated with 0, 0.01, or 1 mM of nucleotides sugars (GDP-Fucose, GDP-Mannose, or UDP-Mannose) for 3 days, and then cell viability was measured. The values were normalized to that of day 0. The values indicate the mean ± SD. ****P<0.0001, **P<0.01, ns: not significant. **(B)** Cell growth assay of A549 cells in either the presence or absence of GDP-Fucose (0, 0.01, or 1 mM) in the culture media. After incubation for 3 days, cells were stained with crystal violet and photographed (upper panel). Stained cells were then lysed and the absorbance at 550 nm of the resultant solution was measured (lower panel). ****P<0.0001, ns: not significant. **(C)** Apoptosis analysis in A549 cells following incubation with 0, 0.01, or 1 mM of GDP-Fucose. Following incubation for 3 days, the cells were fixed and stained with an anti-Annexin V antibody and propidium iodide. The stained cells were analyzed via flow cytometry. The numbers in each of the square areas indicate the percentages of the cells against total cells. **(D)** Cell-cycle analysis in A549 cells following incubation with 0, 0.01, or 1 mM of GDP-Fucose. Following incubation for 3 days, the cells were fixed and stained with propidium iodide. The stained cells were analyzed via flow cytometry.

### GDP-Fucose induces the cellular senescence in A549 cells

To better understand the cellular responses, we repeated the cell viability assay and confirmed a GDP-Fucose dose-dependent decrease in A549 cells (Figure 2A). It is interesting that following 3 days of incubation, the removal of GDP-Fucose from the culture medium increased cell viability after an additional 3 days of incubation (Figure 2B). On the other hand, following 10 days of incubation, the removal of GDP-Fucose (at concentrations of 0.1 and 1 mM) from the culture medium did not increase cell viability, as shown in Figure 2C. We observed strong cell morphological changes following incubation with 1 mM of GDP-Fucose for 10 days, which indicated a strong level of cell enlargement (Figure 2D). It is noteworthy that cell viability could be assessed by measuring intracellular ATP (adenosine triphosphate) levels, and that low cell viability was indicative of low levels of intracellular ATP. Since cell enlargement and a decrease in intracellular ATP levels are typical features of cellular senescence (19, 20), we analyzed β-galactosidase following the incubation of cells with GDP-Fucose (0, 0.01, 0.1 or 1 mM) for 10 days. As shown in Figure 2E, a strong blue stain indicating a high level of β-galactosidase activity was observed inside the cells at the highest tested concentration of 1 mM. These data demonstrate that guanosine-containing nucleotide sugars, particularly GDP-Fucose, tend to induce cellular senescence.

**Figure 2.**
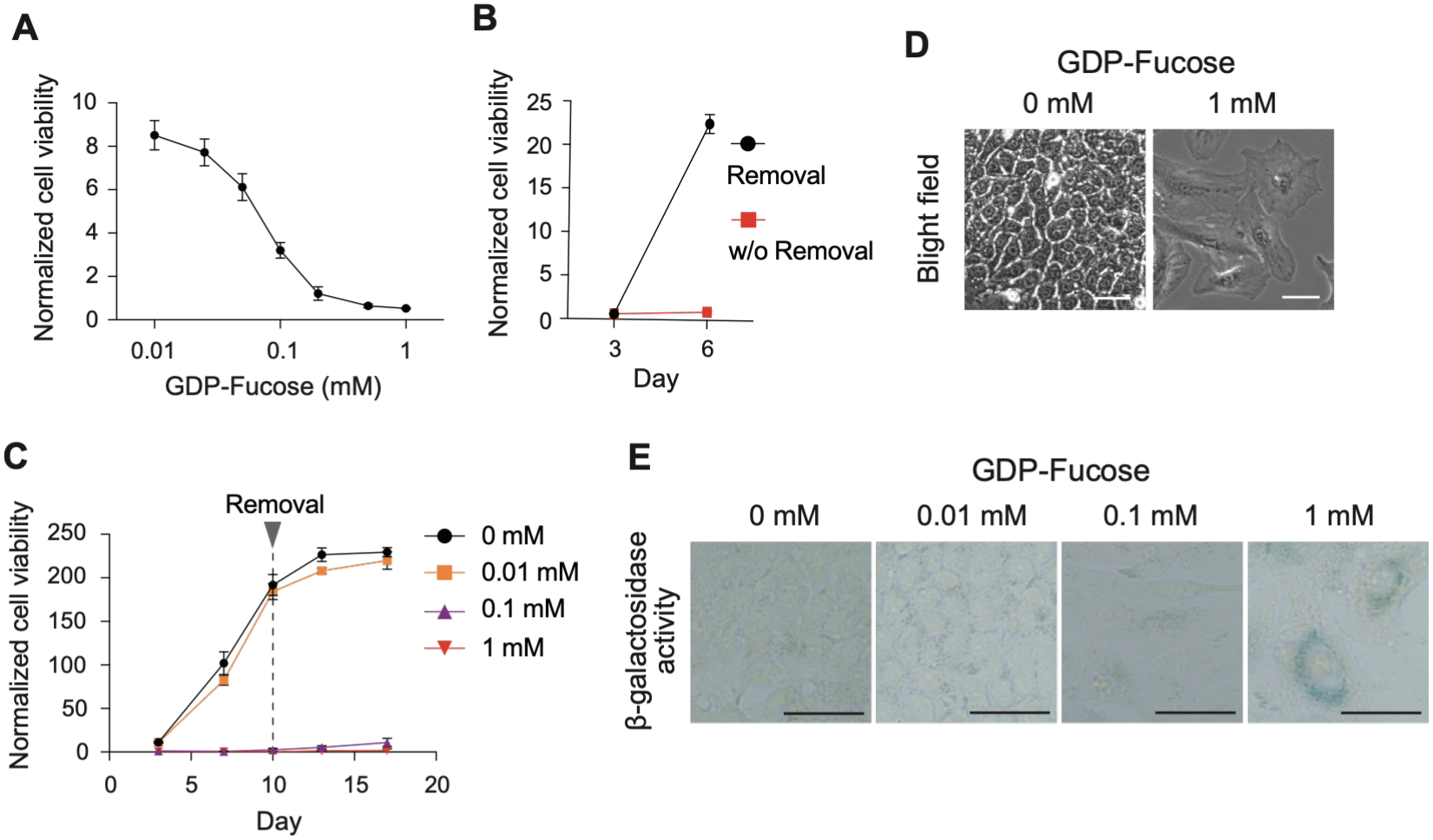
GDP-Fucose induces cellular senescence in A549 cells. **(A)** Cell viability assay of GDP-Fucose in a dose-dependent manner following incubation with GDP-Fucose (0, 0.01, 0.025, 0.05, 0.1, 0.2, 0.5, or 1 mM) for 3 days, and then cell viability was measured. The values were normalized to that of day 0. The values indicate the mean ± SD. **(B)** Cell viability assay with or without (w/o) removal of GDP-Fucose. Following incubation with GDP-Fucose (1 mM) for 3 days, the media was replaced with fresh media with or without GDP-Fucose (1 mM) and was cultured for an additional 3 days. Then, cell viability was measured. The values were normalized to that of day 0. The values indicate the mean ± SD. **(C)** Cell viability assays with or without (w/o) removal of GDP-Fucose —similar to **B**. After incubation with GDP-Fucose (0, 0.01, 0.1 or 1 mM) for 10 days, the media was replaced by fresh media with the same concentration of GDP-Fucose, and was then cultured. The cell viability was analyzed on days 0, 7, 10, 13, and 17. The head of the allow indicates the timing for the removal of GDP-Fucose on day 10. The values were normalized to that of day 0. The values indicate the mean ± SD. **(D)** Cell morphology after incubation with GDP-Fucose. Following incubation with or without GDP-Fucose (1 mM) for 10 days, cells were photographed via microscopy. The representative images are shown. Bars indicate 50 µm. **(E)** Measurement of β-galactosidase activity. Following incubation with GDP-Fucose (0, 0.01, 0.1, or 1 mM) for 10 days, β-galactosidase activity was analyzed using an X-Gal solution. Bars indicate 50 µm.

### Exogenous GDP-Fucose enhances RAS-ERK signaling

To more precisely confirm the phenotypes of cellular senescence, we next focused on RAS activation and its downstream signaling ERK. RAS proteins are small GTPases that consist of four isoforms: NRAS, HRAS, KRAS4A, and KRAS4B (21). RAS proteins cycle between a GDP-bound inactive form and a GTP-bound active form. The active form of RAS can transduce multiple cellular signaling pathways such as the PI3K/AKT and MAPK pathways, among others. (22). To determine the activation state of RAS proteins, we used Raf-1 RBD agarose beads to pull-down the active form of RAS following incubation with A549 cells containing GDP-Fucose. Raf-1 RBD agarose beads contain the RAS-binding domain (RBD) of Raf-1, which allows the beads to capture the GTP-bound active form. Following capture via pulldown, the amount of the active form of RAS was determined via Western blotting with an anti-RAS antibody. As shown in Figure 3A and 3B, we observed an increase in the activated form of RAS following incubation with GDP-Fucose. We also detected a significant increase in the levels of phosphorylated ERKs following incubation with GDP-Fucose, as examined by Western blotting (Figure 3C). Additionally, we examined the expression of Bcl-2 and the level of phosphorylated H2AX (γH2AX). Bcl-2 is an apoptosis regulator that is upregulated during apoptosis (23, 24). On the other hand, γH2AX is involved in DNA repair and can be detected following DNA damage in cells (25, 26). As shown in Figure 3C, Bcl-2 expression was minimal under all conditions. However, we observed a strong level of γH2AX induction following incubation with high concentrations of GDP-Fucose (1 mM). Importantly, the activation of RAS signaling and the presence of DNA damage detectable by the presence of γH2AX are two typical features of cellular senescence (27); therefore, these data strongly suggest that GDP-Fucose induces cellular senescence.

**Figure 3.**
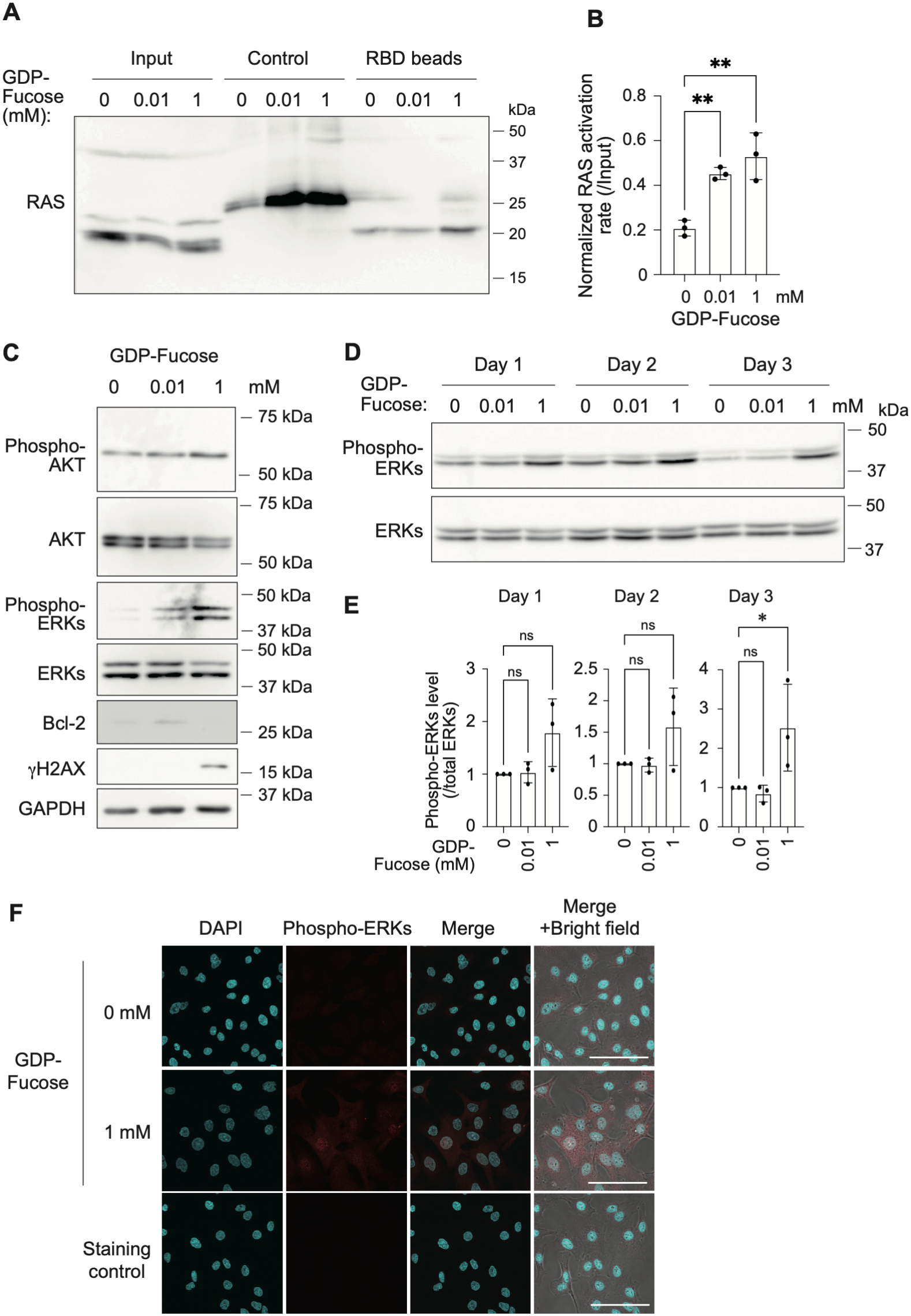
GDP-Fucose enhances RAS-ERK signaling in A549 cells. **(A)** Western blotting for the activation form of RAS. Following incubation with GDP-Fucose (0, 0.01, or 1 mM) for 3 days, cells were lysed and incubated with Raf1-RBD agarose beads. The resultant solution was centrifuged, and the proteins that were bound to Raf1-RBD agarose beads were eluted and analyzed via Western blotting with an anti-RAS antibody. A representative result is shown. **(B)** The band intensities are from the 3 independent experiments in **A**. The intensities were measured with Fuji software. The intensities of the activation form of RAS were normalized to total RAS in input samples. The values indicate the mean ± SD. **P<0.01. **(C)** Western blotting for phosphorylated AKT (phospho-AKT), total AKT, phosphorylated ERKs (phospho-ERKs), total ERKs, Bcl-2, and γH2AX in A549 cells after incubation with GDP-Fucose (0, 0.01, 1 mM) for 3 days. GAPDH was used as the loading control. **(D)** Western blotting for phosphorylated ERKs (phospho-ERKs) and total ERKs in a time-dependent manner. Following incubation with GDP-Fucose (0, 0.01, 1 mM) for 1, 2, and 3 days, the cells were lysed and the resultant cell lysates were analyzed. **(E)** The band intensities of phospho-ERKs from the 3 independent experiments in **D**. The intensities of the phospho-ERKs were normalized to total ERKs. The values indicate the mean ± SD. *P<0.05, ns: not significant. **(F)** Immunocytochemistry for phosphorylated ERKs (phospho-ERKs). Cells were incubated with or without GDP-Fucose (1 mM) for 3 days and then analyzed. Counter staining with DAPI was also performed. Bars indicate 100 µm.

In further experiments, we analyzed the time-dependent phosphorylation levels of ERKs (Figure 3D and 3E) and observed an increase in the phosphorylated ERK levels under GDP-Fucose treatment. Immunocytochemical analysis revealed stronger staining signals that suggested phosphorylated ERKs in both the cytoplasm and nuclear lesions. as shown in Figure 3F. These data also suggest that GDP-Fucose enhances RAS-ERK signaling that involves the induction of cellular senescence.

### GDP-Fucose induces senescence-associated secretary phenotype (SASP) factors

It is well known that the gene expression profiles dramatically change in senescent cells. These cells strongly express the cytokines, chemokines, and growth factors that are collectively known as factors of the senescence-associated secretory phenotype (SASP). To elucidate this phenotype, we conducted an RNA sequencing analysis on cells under four conditions: in a steady state; in incubation with GDP-Fucose (1 mM) for 3 days; in incubation with GDP-Fucose (1 mM) for 10 days; and, against a buffer control. The principal component analysis (PCA) plot in Figure 4A indicates the dramatic changes in gene expression profiles following incubation with GDP-Fucose. A heatmap also reveals time-dependent changes; the gene expression profiles differed significantly between cells following 3 and 10 days of incubation, which reflects the early and late stages of cellular senescence, respectively (Figure 4B). In addition, we analyzed the functional significance of these changes in gene expression using gene ontology (GO) annotations for biological processes, Kyoto Encyclopedia of Genes and Genomes (KEGG) annotations, and Reactome pathway annotations. When comparing the cells incubated with GDP-Fucose for 10 days against the buffer control, we analyzed the top 620 genes that were upregulated (log_2_Fc >2) and the top 481 genes that were downregulated (log_2_FC<-2). We found that almost upregulated genes were annotated to immune responses, whereas downregulated genes were annotated to cell-cycle regulation. This strongly indicates that GDP-Fucose induces cell-cycle arrest and enhances the expression of SASP factors, which are representative features of cellular senescence (Supplementary Tables S1-S6). Notably, cellular senescence is directly assigned to Reactome pathway annotations when analyzing upregulated genes (Supplementary Table S3).

**Figure 4.**
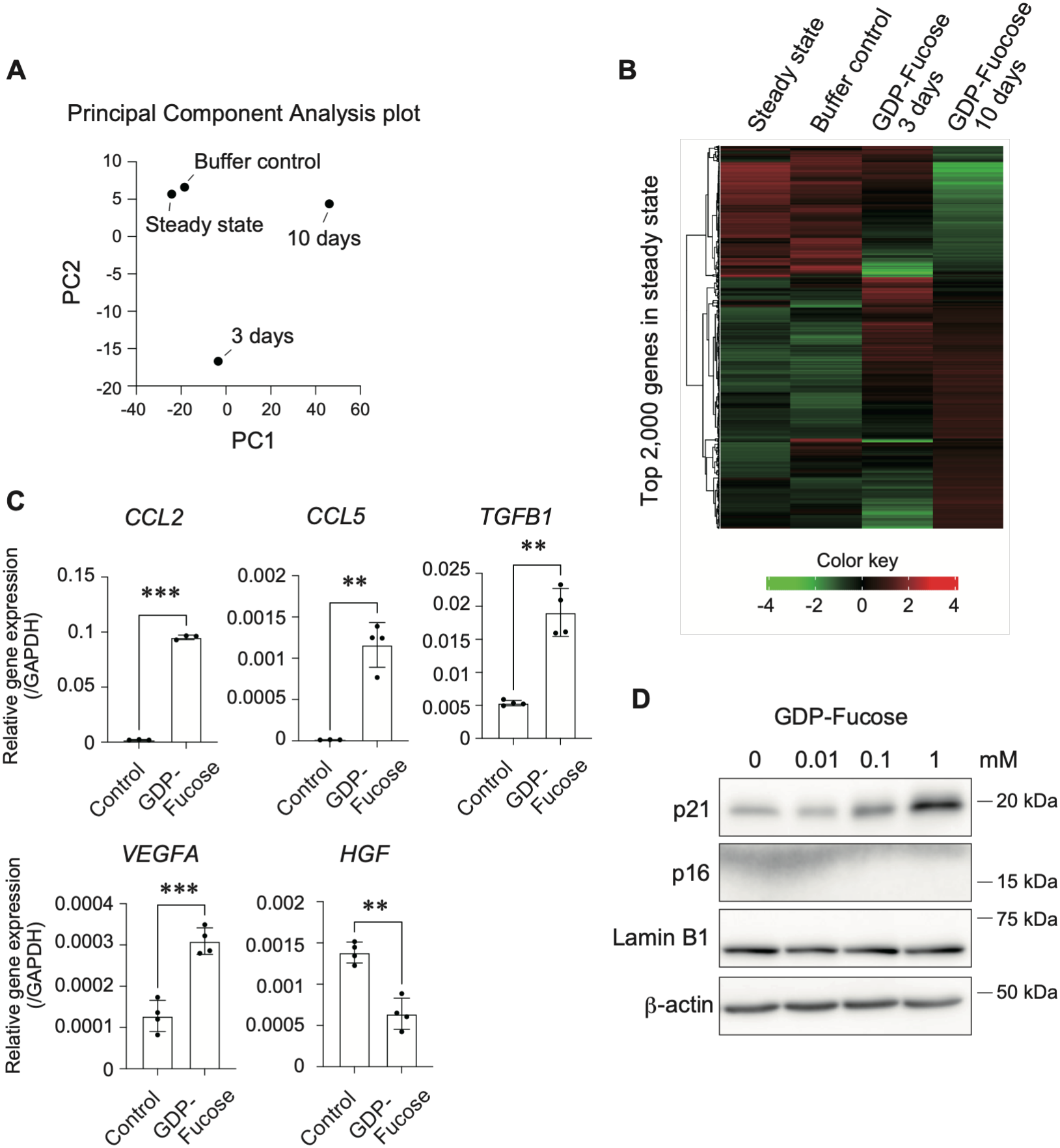
GDP-Fucose upregulates the factors of senescence-associated secretary phenotype (SASP). **(A)** Principal component analysis (PCA) plot generated from the RNA sequencing analysis of A549 cells. Four different conditions were analyzed: steady state, incubation with GDP-Fucose (1 mM) for 3 days, incubation with GDP-Fucose (1 mM) for 10 days, and a buffer control. **(B)** A heatmap indicating gene expression profiles was generated from the RNA sequencing analysis of A549 cells. The top 2,000 genes expressed in the cells under a steady state were analyzed. **(C)** Gene expression levels of *CCL2*, *CCL5*, *TGFB1*, *VEGFA*, and *HGF* in A549 cells. Following 10 days of incubation with or without GDP-Fucose (1 mM), gene expressions were analyzed via RT-qPCR. The expressions are normalized to GAPDH and indicate the mean ± SD. **P<0.01, ***P<0.001. **(D)** Western blotting for p21, p16, and lamin B1 in A549 cells following incubation with GDP-Fucose (0, 0.01, 1 mM) for 10 days. β-actin was used as the loading control.

As described above, cytokines, chemokines, and growth factors such as *IL-6* (interleukin-6), *IL-8* (interleukin-8), *CCL2* (C-C motif chemokine ligand 2), *CCL5* (C-C motif chemokine ligand 5), *TGFB1* (transforming growth factor β1), *VEGFA* (vascular endothelial growth factor A), and *HGF* (hepatocyte growth factor) are identified as SASP factors derived from senescent cells (28). To analyze the gene expression levels of these factors, we again incubated the cells either with or without GDP-Fucose (1 mM) for 10 days and conducted reverse-transcription quantitative polymerase chain reaction (RT-qPCR) analysis. As shown in Figure 4C, *CCL2*, *CCL5*, *TGFB1*, and *VEGFA* were significantly upregulated following incubation with GDP-Fucose. The expressions of *IL-6* and *IL-8* genes were undetectable under both conditions, and the *HGF* gene expression was decreased by treatment with GDP-Fucose. Taken together, our gene expression analyses revealed that GDP-Fucose induces cellular senescence that is followed by the expressions of the SASP factors.

On the other hand, we additionally examined the expression of the proteins p21, p16, and lamin B1 following 10 days of incubation in a GDP-Fucose dose-dependent manner. The proteins p21 and p16 are well known to be upregulated during the incubation of cellular senescence, while lamin B1 is downregulated (29, 30). Figure 4D shows the conditions under which p16 was not induced and lamin B1 was not decreased, while p21 was significantly increased. These data also support our finding that GDP-Fucose induces cellular senescence.

### GDP-Fucose treatment suppresses tumor growth in mouse xenograft models

Next, we attempted to analyze whether treatment with GDP-Fucose could suppress tumor growth in *in vivo*. We used mouse xenograft models with A549 cells, as well as two human pancreatic cancer cell lines: Panc-1 and BxPC3. For the A549 cells, we administered GDP-Fucose 4 times when tumor volume reached approximately 200 mm^3^ (Figure 5A, upper panel). It is interesting that GDP-Fucose treatment significantly suppressed tumor growth, as shown in Figure 5B. Following this treatment, we used immunohistochemistry to analyze the phosphorylated ERKs (phospho-ERKs) and γH2AX in tumor tissues. The nuclear localization of phosphorylated ERKs observed in the tumors treated with GDP-Fucose was greater than that in the control tumors, which indicates that GDP-Fucose induces a comparatively stronger RAS-ERK level of signaling in tumors (Figure 5C). Also, the number of γH2AX-positive cells was increased in the tumors treated with GDP-Fucose (Figure 5D). The *in vivo* assay results demonstrate that DNA damage is followed by the induction of senescence.

On the other hand, we additionally tested the cell viability of Panc-1 and BxPC3 cells in a GDP-Fucose dose-dependent manner and confirmed a suppressive effect similar to that observed in A549 cells (Figure 5E). In xenograft models, we administreted GDP-Fucose a total of 7 times after the tumor volume reached approximately 200 mm^3^ (Figure 5A, lower panel). It is noteworthy that the tumors tended to be smaller with treatment than without, as shown in Figure 5F. According to these data, GDP-Fucose inhibits tumor growth by inducing phenotypes of cellular senescence such as enhanced RAS-ERK signaling and DNA damages in *in vivo*.

### GDP-Fucose is incorporated via an equilibrative nucleotide transporter

In further experiments, we attempted to clarify the mechanisms by which extracellular GDP-Fucose modifies intracellular events such as the activations of both RAS-ERK signaling and DNA damage. To address this, we examined whether extracellular GFP-Fucose is incorporated inside the cells. Following incubation with or without GDP-Fucose (1 mM) for 1, 2, or 3 days, nucleotide sugars inside the cells were extracted and analyzed via high-performance liquid chromatography (HPLC). Nine types of nucleotide sugars were analyzed: UDP-GlcNAc (uridine diphosphate-*N*-acetylglucosamine), UDP-GalNAc (uridine diphosphate-*N*-acetylgalactosamine), UDP-Glc (uridine diphosphate-glucose), UDP-Gal (uridine diphosphate-galactose), UDP-GlcA (uridine diphosphate-glucuronic acid), UDP-Xyl (uridine diphosphate-xylose), GDP-Man (guanosine diphosphate-mannose), GDP-Fucose, and CMP-NA (cytidine monophosphate-*N*-acetylneuraminic acid). In Figure 6A and 6B, it is noteworthy that the content of GDP-Fucose inside the cells was transiently increased on day 1. Also, GDP-Man continued to increase during 3 days of incubation, whereas several UDP-based nucleotide sugars such as UDP-Glc, UDP-Gal, UDP-GlcA, and UDP-Xyl were significantly decreased. CMP-NA did not change during the 3 days of incubation (Supplementary Figure S2). These results are a significant indication that extracellular GDP-Fucose is incorporated inside the cells within a day, and also that is likely modulates the metabolism of nucleotide sugars.

**Figure 5.**
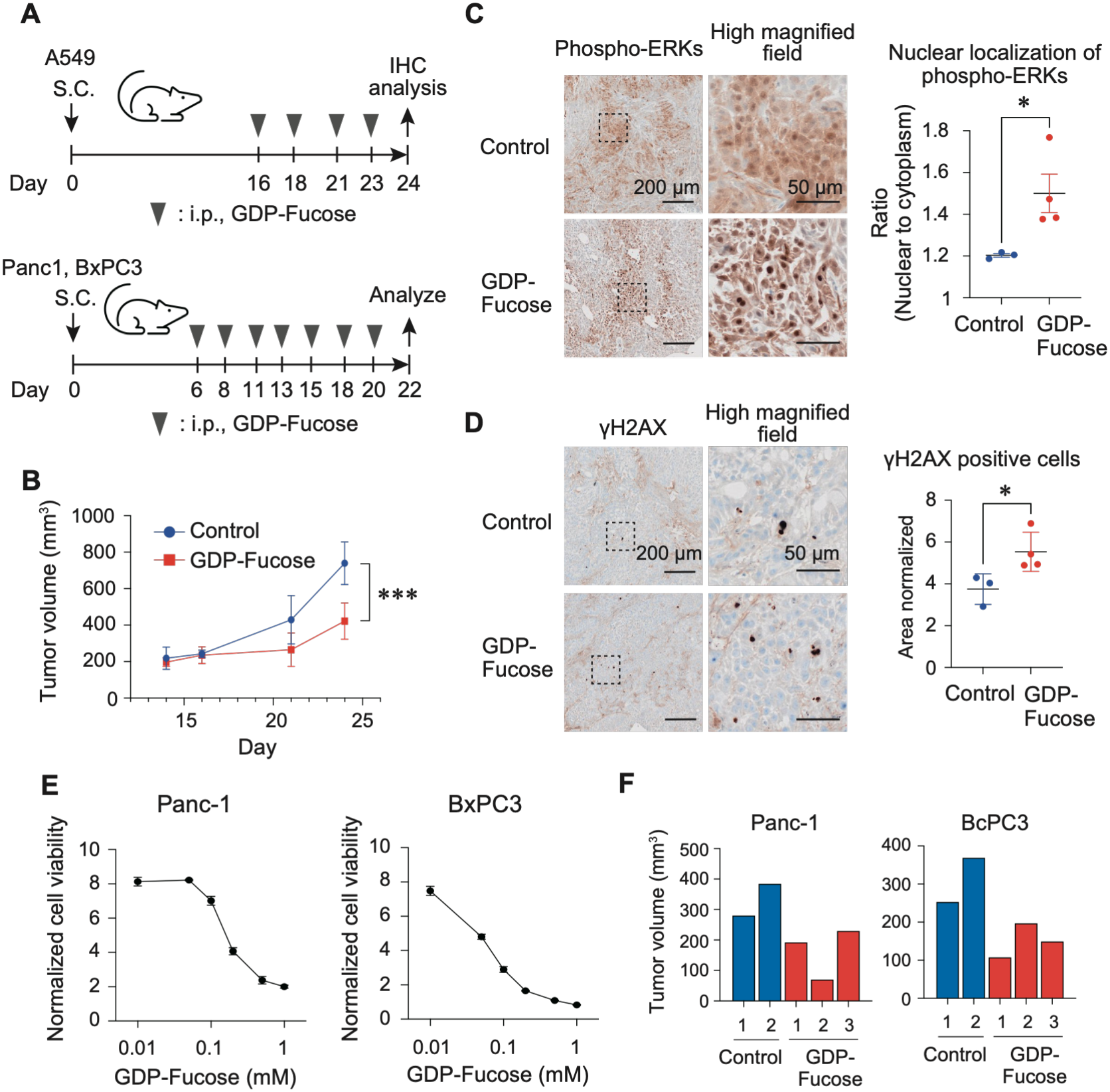
GDP-Fucose treatment suppresses tumor growth in mouse xenograft model. **(A)** Schedule for treatment with GDP-Fucose in a mouse xenograft model. Following the subcutaneous injection (S.C.) of A549, Panc-1, or BxPC-3 cells and the cells reached their tumor size of approximately 200 mm^3^, GDP-Fucose was intraperitoneal administrated (i.p.) several times. The arrow heads indicate the time points for treatment. **(B)** Tumor volume generated from A549 cells. Red line indicates the tumors treated with GDP-Fucose (n=4), while the blue line indicates the control tumors treated with PBS (n=3). The values indicate the mean ± SD. ***P<0.001. **(C)** Immunohistochemistry for phosphorylated ERKs (phosphor-ERKs) in tumors generated from A549 cells with or without GDP-Fucose (left panels). Bars indicate either 200 or 50 µm. The ratio indicating nuclear localization was calculated by dividing the nuclear signal intensity by cytoplasmic signal intensity (right panel). Four tumors treated with GDP-Fucose and 3 control tumors treated with PBS were analyzed. Thirty cells were analyzed in total 3 randomized sections of each tumor. The values indicate the mean ± SD. *P<0.05. **(D)** Immunohistochemistry for phosphorylated H2AX (γH2AX) in tumors generated from A549 cells (left panels). Bards indicate either 200 or 50 µm. Four tumors treated with GDP-Fucose and 3 control tumors treated with PBS were analyzed. The number of γH2AX positive cells were counted in 5 to 24 randomized areas in each tumor. The values indicate the mean ± SD. *P<0.05. **(E)** Cell viability assay for Panc-1 and BxPC3 cells in a GDP-Fucose-dose dependent manner. Following incubation with GDP-Fucose (0. 0.01, 0.05, 0.1, 0.2, 0.5, or 1 mM) for 3 days, the cell viability was measured. The values indicate the mean ± SD. **(F)** Tumor volume generated from Panc-1 or BxPC3 cells following treatment with or without GDP-Fucose. The red bars indicate the 3 tumors treated with GDP-Fucose, while the blue bars indicate the 2 control tumors treated with PBS.

**Figure 6.**
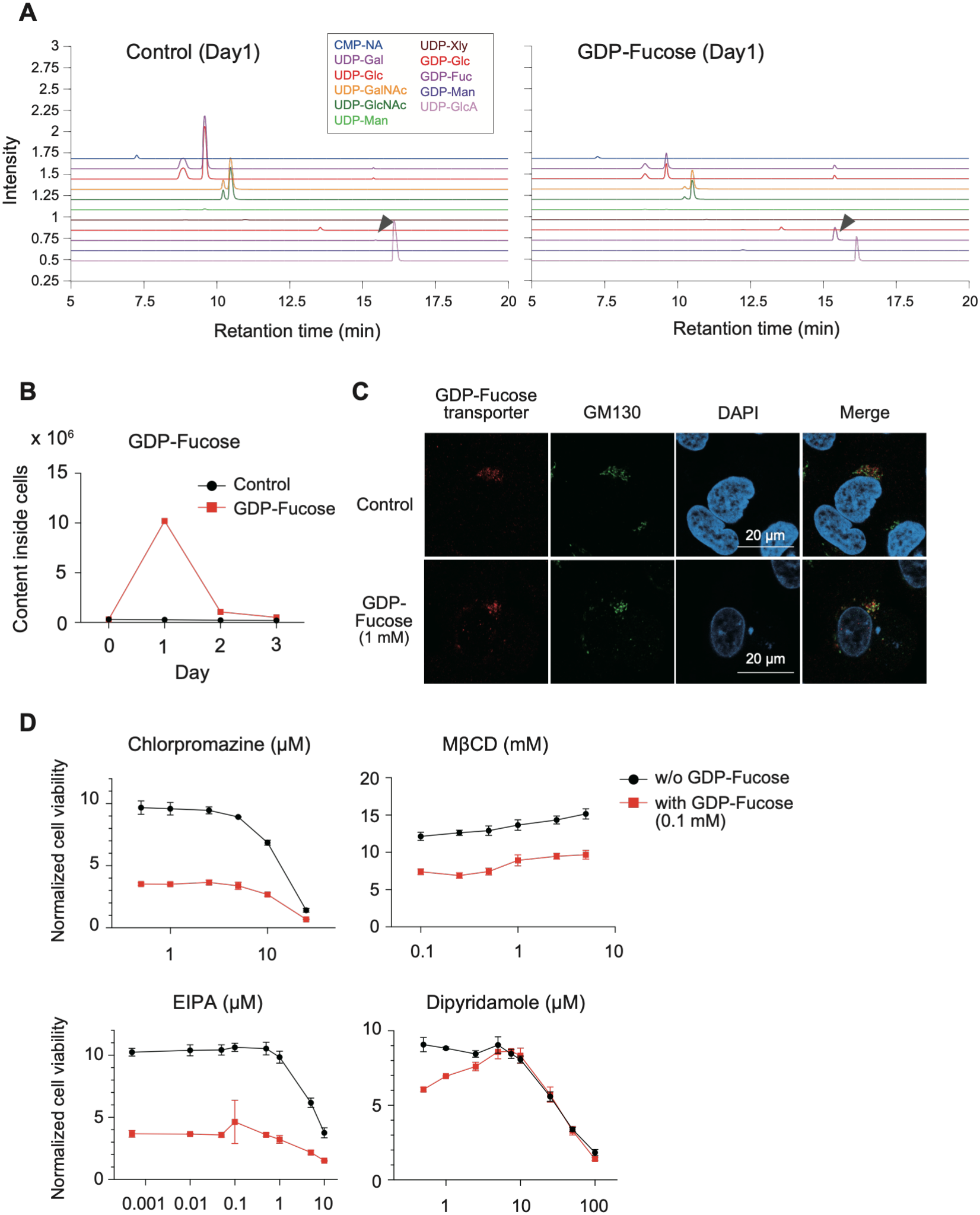
Equilibrative nucleoside transporters (ENTs) are involved in GDP-Fucose incorporation of A549 cells. **(A)** Representative chromatograms for analyzing the contents of nucleotide sugars. A549 cells were incubated with or without GDP-Fucose (1 mM) for 1 day, then nucleotide sugars were extracted from the cells and analyzed via high-performance liquid chromatography (HPLC). Arrowheads indicate the peaks for GDP-Fucose. **(B)** The content of GDP-Fucose detected in **A**. The samples were spiked with TDP-Glc (1 nmol) as an internal control, and the nucleotide sugar levels were normalized by their protein concentrations. **(C)** Immunocytochemistry of GDP-Fucose transporter (SLC35C1) and GM130. Following incubation with or without 1 mM of GDP-Fucose for 3 days, cells were fixed and permeabilized, and were then stained with either primary antibodies and Alexa594- or Alexa488-conjugated secondary antibodies. Counter staining with DAPI was also performed. Bars indicate 20 µm. **(D)** Cell viability assay was developed in a compound dose-dependent manner. Cells were cultured with chlorpromazine (0, 0.5, 1, 2.5, 5, 10, or 25 µM), MβCD (0, 0.1, 0.25, 0.5, 1, 2.5, or 5 mM), EIPA (0, 0.005, 0.01, 0.05, 0.1, 0.5, 1, 5, or 10 µM), or dipyridamole (0, 0.5, 1, 2.5, 5, 7.5, 10, 25, 50, or 100 µM) for 3 days, then cell viability was measured. The red line indicates the condition under the presence of GDP-Fucose (0.1 mM), while the black line indicates the control condition without (w/o) GDP-Fucose. The values indicate the mean ± SD.

This is why we next attempted to identify what is responsible molecule for GDP-Fucose incorporation. SLC35C1, a transporter for GDP-Fucose, is expressed in the Golgi apparatus membrane (31, 32). This molecule imports GDP-Fucose from the cytoplasmic region to the lumen of the Golgi apparatus. To determine whether SLC35C1 is involved in the cellular incorporation of GDP-Fucose, we used immunocytochemistry to analyze its subcellular localization. As Figure 6C shows, following incubation with GDP-Fucose (1 mM), SLC35C1 was expressed in the Golgi apparatus, but it was not expressed in the plasma membrane. This is a significant indication that SLC35C1 is not involved in incorporating GDP-Fucose into cells from the culture medium. Given the physical properties of GDP-Fucose and the fact that it cannot passively transport across the plasma membrane, we next focused on endocytosis.

The endocytosis machinery is currently classified into several types: phagocytosis (33), macropinocytosis (34), clathrin-mediated endocytosis (35), and caveolae-dependent endocytosis (36). To determine the machinery is involved in the incorporation of GDP-Fucose, we performed cell viability assays under the presence or absence of GDP-Fucose (0.1 mM) using chlorpromazine to inhibit clathrin-dependent endocytosis (37), methyl-β-cyclodextrin (MβCD) to inhibit caveolae-mediated endocytosis (38), and EIPA [5-(N-ethyl-N-isoprophyl)amiloride] to inhibit macropinocytosis (39). As shown in Figure 6D, these three compounds slightly moderated the effect of GDP-Fucose, which indicated that these three types of endocytosis are not critically involved in the incorporation of GDP-Fucose. Regarding these data, we additionally tested the cells with dipyridamole, which is an inhibitor of equilibrative nucleoside transporters (ENTs) (40, 41) and found that dipyridamole completely cancels the suppressive effect that GDP-Fucose exerts on cell viability in a dose-dependent manner (Figure 6B). This cancelable effect was observed at concentrations as high as 10 µM, while cellular cytotoxicity was detected at concentrations higher than 10 µM. These data suggest that GDP-Fucose is incorporated via ENTs at which point it induces cellular senescence.

### Guanosine-containing bioactive substances decrease intracellular ATP levels

A nucleotide sugar consists of a monosaccharide and a nucleotide. To determine which moiety of GDP-Fucose is responsible for inducing cellular senescence, we performed a cell viability assay again with GDP, Fucose, or Mannose in A549 cells. As shown in Figure 7A, GDP, but not Fucose and Mannose, significantly decreased cell viability. This suggests that the GDP moiety of GDP-Fucose plays a role in this particular effect.

**Figure 7.**
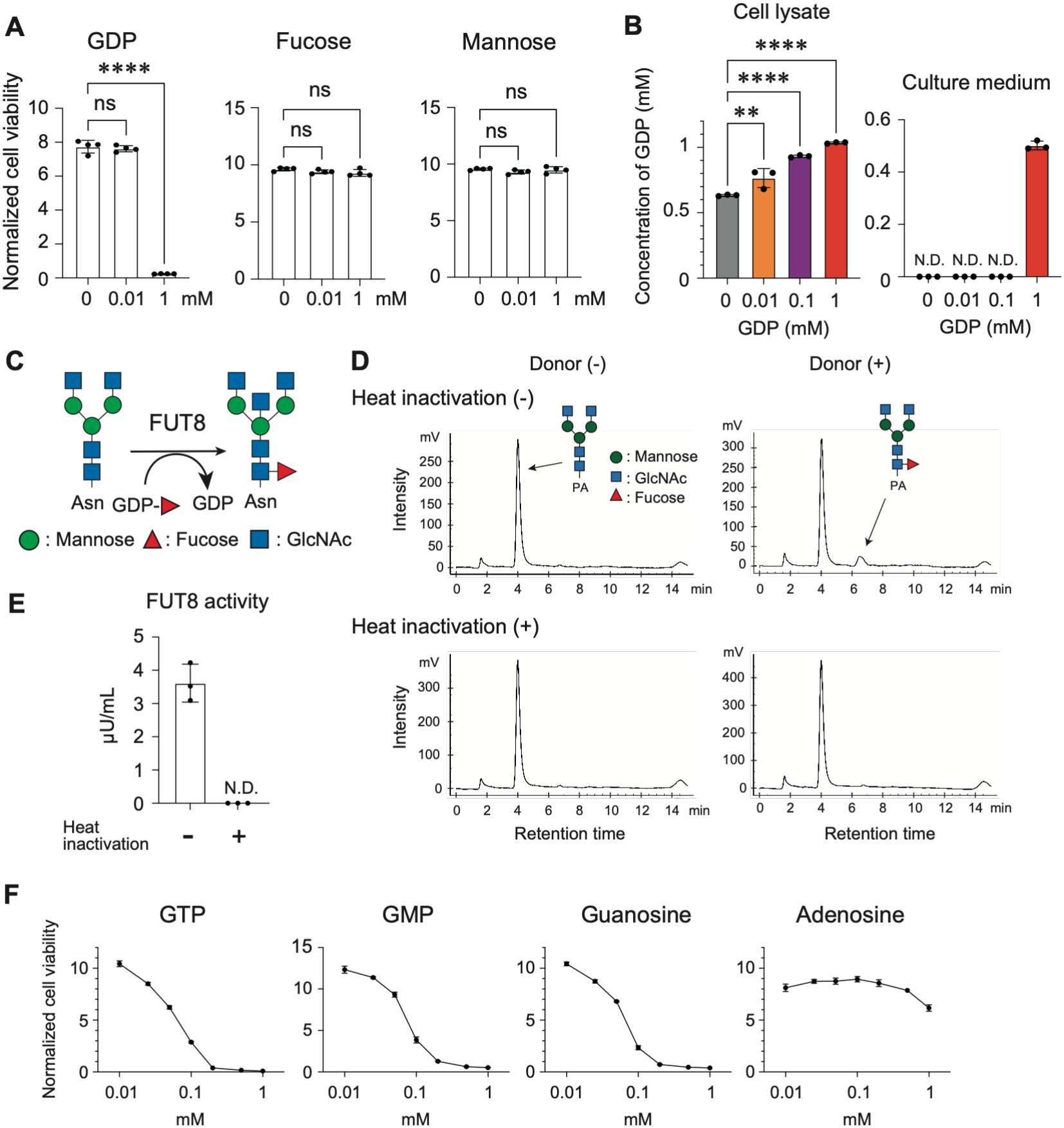
GTP, GDP, GMP, and guanosine are involved in the induction of cellular senescence. **(A**) Cell viability assay of A549 cells following incubation with GDP (0, 0.01, and 1mM), Fucose (0, 0.01, and 1 mM), or Mannose (0. 0.01, and 1 mM). Following incubation for 3 days, the cell viability was measured, and the values were normalized to that of day 0. The values indicate the mean ± SD. ****P<0.0001, ns: not significant. **(B)** Measurement of the concentration of GDP in the cell lysate and culture medium following incubation with A549 cells with GDP (0, 0.01, 0.1, or 1 mM) for 3 days. **P<0.01, ****P<0.0001, N.D.: not detected. **(C)** An illustration indicating FUT8 enzymatic activity. FUT8 transfers the fucose moiety from GDP-Fucose onto the innermost *N*-acetylglucosamine (GlcNAc) residue of the *N*-glycan backbone. **(D)** Histograms of the high-performance liquid chromatography (HPLC) analysis for the enzymatic activity of FUT8 in human serum. Following incubation of the human serum with the pyridylaminated donor substrate, the products were analyzed via HPLC. Heat inactivated serum was also analyzed as a negative control. **(E)** FUT8 activity analyzed in **D**. The activity was calculated by the intensity of the product peak. Three independent experiments were performed and the activity is shown as the mean ± SD. N.D.: not detected. **(F)** Cell viability assay of A549 cells in guanosine-containing nucleotides, guanosine or adenosine dose-dependent manners. Following incubation with 0, 0.01, 0.025, 0.05, 0.1, 0.2, 0.5, or 1 mM of GTP, GMP, guanosine, and adenosine for 3 days, the cell viability was measured. The values were normalized to that of day 0. The values indicate the mean ± SD.

Based on these data, we next analyzed the dynamics of GDP inside the cells (in cell lysate) and in culture medium following incubation with GDP for 3 days. As shown in the left panel of Figure 7B, GDP concentration inside the cells significantly increased in a GDP dose-dependent manner. It is noteworthy that GDP concentration (1 mM) in the culture medium was decreased to approximately 0.5 mM following incubation (Figure 7B, right panel). The resultant value indicating decreased GDP concentration approximates that of the value of GDP concentration increase in the cell lysate, which suggests that extracellular GDP is incorporated into the cells. In addition, we attempted to identify the mechanisms by which GDP is generated in the extracellular region of a human body. One possibility is that it is generated directly from GDP-Fucose via non-specific hydrolysis. We also considered the possibility of enzymatic activity by FUT8 (α1,6-fucosyltransferase), which catalyzes the transfer of a fucose moiety of GDP-Fucose to *N*-glycans that results in a release of GDP (Figure 7C) (10, 11). It is interesting that Figure 7D and 7E show that the enzymatic activity of FUT8 was detected in human serum, which indicates that the extracellular FUT8 would generate free GDP in the extracellular region. Free GDP could enter cells, activate RAS, and damage DNA, which would result in the induction of cellular senescence.

Finally, we used cell viability assays to test the bioactivity of other related substances, such as GTP (guanosine triphosphate), GMP (guanosine monophosphate), guanosine, and adenosine. It is noteworthy that GTP, GMP, and guanosine, but not adenosine, greatly decreased intracellular ATP levels, which is similar to the cases of GDP-Fucose and GDP (Figure 7F). In conclusion, these data suggest that guanosine-containing nucleotide sugars GTP, GDP, and GMP generate guanosine, and guanosine induces cellular senescence (Figure 8).

**Figure 8.**
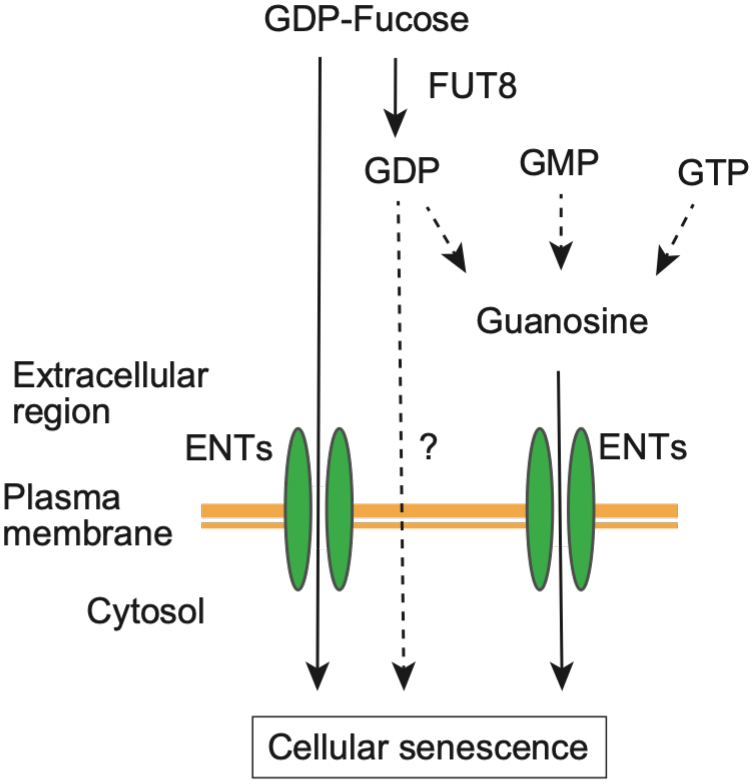
Working hypothesis of guanosine and guanosine-related molecules. GDP is generated from GDP-Fucose by the action of FUT8 in the extracellular region. GDP-Fucose and guanosine could be generated from GTP, GDP, and GMP are transported via equilibrative nucleoside transporters (ENTs), and these then induce cellular senescence.

## Discussion

In the present study, we found a non-canonical function of GDP-Fucose in the induction of cellular senescence. We also elucidated how guanosine-containing nucleotides such as GTP, GDP, GMP, and guanosine itself, induce cellular senescence. These substances are novel, and therefore there exists no report of them being related to cellular senescence.

An important observation is that the GDP moiety appears to make a substantial contribution to the biological activity of GDP-fucose. GDP alone decreased intracellular ATP levels, whereas free fucose and mannose did not exhibit this effect under the examined conditions (Figure 7A). In addition, other guanosine-containing molecules such as GTP, GMP, and guanosine also decreased intracellular ATP levels (Figure 7F). These findings suggest that the observed cellular responses could be related to guanosine-containing molecules rather than to the monosaccharide moiety of GDP-Fucose. One possible explanation is that it is either the intracellular metabolism or the availability of guanine nucleotides that influences the cell-signaling pathways. Since RAS activity depends on the cycling between GDP- and GTP-bound states, disturbances in guanine nucleotide metabolism could potentially affect RAS signaling. A high concentration of GDP would increase the ratio of the GTP-bound activation form of RAS and impair its cycling between the active and inactive forms. This could occur via a disturbance in the functions of the guanine-nucleotide exchange factor (GEF) and/or in the GTPase-activating protein (GAP). Although no studies have demonstrated a direct inhibition of cell viability by GDP, reports in the literature cite how supplying guanosine could increase the amount of GTP, as well as possibly GDP and GMP, which would greatly inhibit the cell growth in Jurkat cells (42). As of this writing, a specific receptor for neither GDP-Fucose nor GDP has been identified in the plasma membrane. It is noteworthy that the purinergic receptors: P1, P2X, and P2Y, are expressed on the cell surface (43, 44). ATP, UDP, and related molecules such as adenosine are able to transduce cell signals through such receptors (45). However, supplying adenosine had a minimal effect on cell viability (Figure 7F). On the other hand, equilibrative nucleoside transporters (ENTs) have been identified for their uptake of extracellular nucleotides such as uridine, thymidine, cytidine, adenosine, and guanosine (41). Dipyridamole is an inhibitor of ENTs and in the present study it completely suppressed the effects of GDP-Fucose effects (Figure 6B), which indicates that the guanosine generated from related molecules is transported via ENTs and induces cellular senescence (Figure 8). Nevertheless, further investigation of nucleotide uptake, metabolism, and RAS regulatory mechanisms is necessary to better understand the precise mechanism(s) by which extracellular guanosine-containing molecules enhance RAS activity and induce cellular senescence.

Several research groups, including our own, have measured the extracellular enzymatic activity of glycosyltransferases. Lau and colleagues focused on the sialyltransferase: ST6GAL1, and described how extrinsic sialylation by ST6GAL1 suppresses granulopoiesis in progenitor cells (46, 47). Regarding FUT8, its enzymatic activity of it in serum is also being investigated for use as a possible biomarker. For example, Lin and colleagues reported a positive association between blood FUT8 activity and renal tubulointerstitial injury in patients with IgA nephropathy (48). FUT8 enzymatic activity is also reported to be present in extracellular vesicles (49, 50). Therefore, extracellular FUT8 could play a role in other biological processes. In several types of cancer, FUT8 is overexpressed, and this contributes to the enhancement of malignancy (51–53). The levels of extracellular FUT8 should be increased in the microenvironment of the cancers mentioned here, which could be one reason for the generation of free GDP in the extracellular space. Free GDP could contribute to the generation of guanosine at which point it would be transported into the cells via nucleotide transporters and could function as an inducer of cellular senescence.

A significant gap remains between cellular senescence and organismal aging. As described above, strong cellular stresses induced by irradiation, exposure to hydrogen peroxide (H_2_O_2_), and inhibition of DNA replication have been identified as experimental inducers (1–4). However, there are not considered to be physiological inducers of organismal aging because these stresses are not common in daily life. To better understand organismal aging, it is necessary to investigate novel bioactive substances under physiological conditions. The molecules identified in the present study, GDP-Fucose and guanosine-containing nucleotides, would be good candidates for further research. Imae and colleagues analyzed the changes in the amount of nucleotide sugars in aged mouse tissues and found no significant difference in the amount of GDP-Fucose between young and old mouse tissues (54). This suggests that GDP-Fucose is not involved in organismal aging, but several concerns remain unresolved. For example, local changes in the microenvironment remain unknown because past analysis has focused on whole tissues, and there exists no data indicating guanosine-containing nucleotides. More detailed investigations is required to address these concerns and clarify the cause-and-effect relationships with organismal aging.

On the other hand, cellular senescence and oncogenesis are closely related processes. Cellular senescence is a phenotype of limited cell division, whereas cancer cells exhibit the ability to divide continuously. This indicates that there are common mechanisms that define cell fate. Senolysis, the specific elimination of senescent cells, is a developing key concept (55). In that technology, sensing β-galactosidase activity could target senescent cells. It is interesting that the novel effect of GDP-Fucose on cell growth inhibition might occur in broad types of cancer, as shown in Figure 1A and 5E. Also, it should be noted that GDP-Fucose levels are increased in the tissues of patients with hepatocellular carcinoma (56). Based on these results and knowledge, we hypothesize that combining senolysis with the induction of cellular senescence via either GDP-Fucose or guanosine-containing nucleotides could be an effective future therapy for cancer patients (57).

By uncovering the new roles of guanosine and guanosine-related molecules in driving cellular senescence, the present study could be a potential trigger to elucidate the novel aspects of physiological aging mechanisms. These findings could influence other research fields such as oncology and could contribute to translationally viable anti-aging and anti-cancer medical interventions.

## Declarations

### Availability of data and materials

All data generated or analyzed in this study are included in this published article.

### Consent for publication

All authors agreed to the submission and publication of this manuscript.

### Authors’ contributions

YO designed the study. NK, KN, and YO performed the experiments. NK, KN, and YO analyzed the data. YO drafted the original manuscript. NT revised the manuscript.

## Acknowledgements

We wish to thank James L. McDonald for English editing. We also greatly appreciate Dr. Yoichiro Harada at Nagoya University and Dr. Miki Tanaka-Okamoto in our laboratory for their kind scientific support.

