## Supplementary figures and images for "Guanosine and its related molecules are identified as inducers of cellular senescence"

### Supplementary Figures

#### Supplementary Figure S1

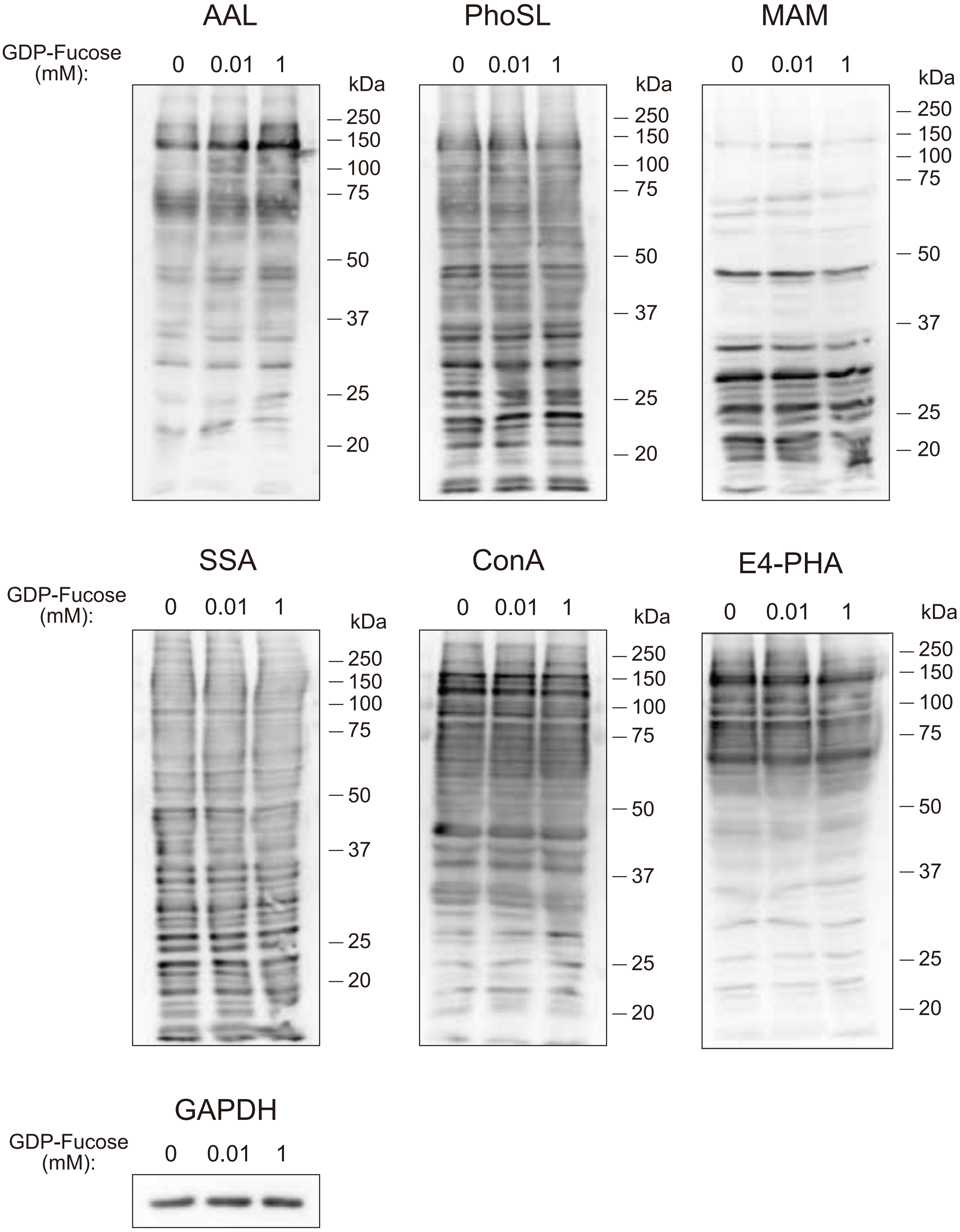

#### Supplementary Figure S2

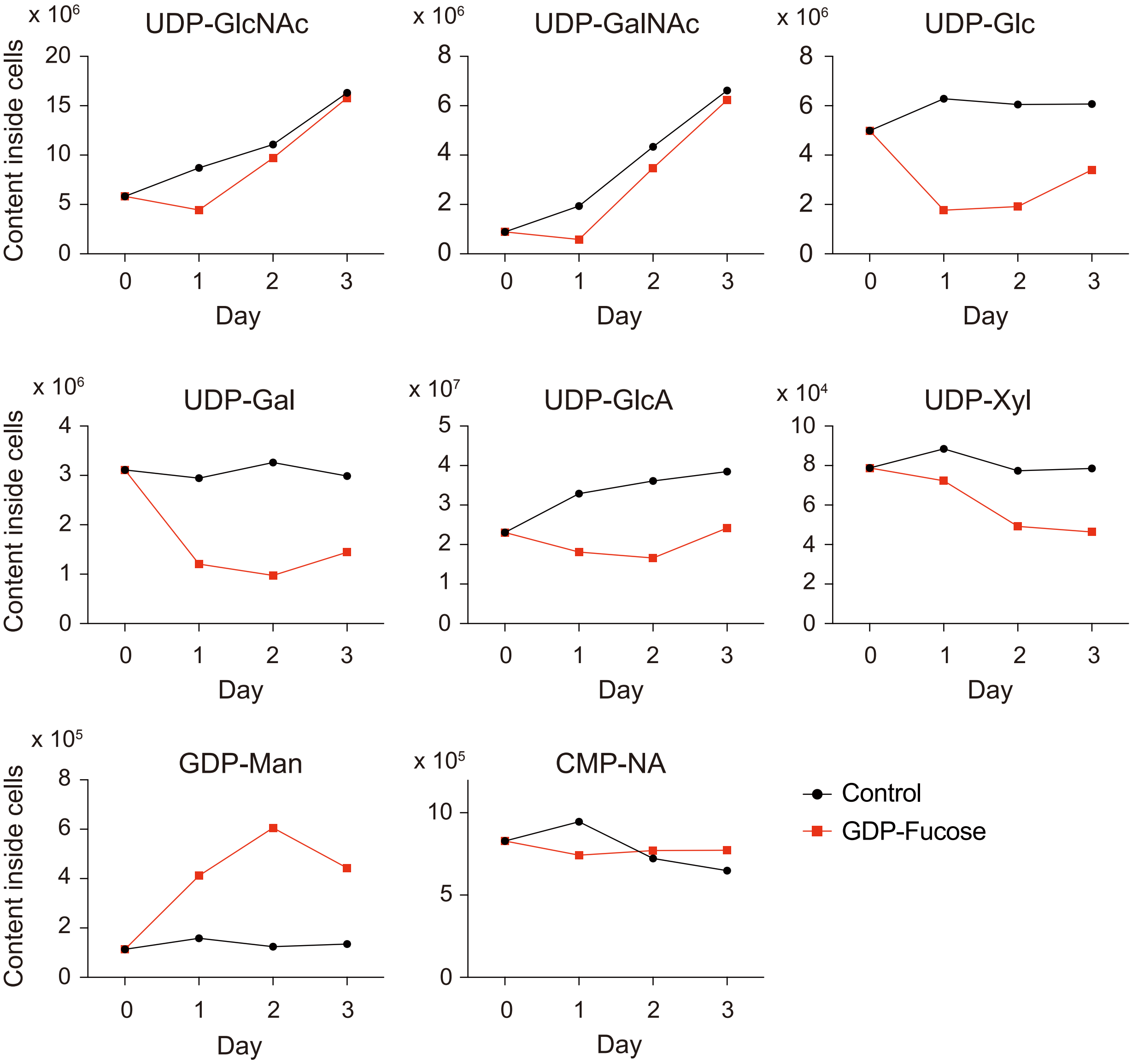
