## Supplementary Information for "Guanosine and its related molecules are identified as inducers of cellular senescence"

**Materials and methods for lectin blotting**

Preparation of cell lysates and SDS-PAGE were carried out in the same procedures as those used for Western blotting. Following transferal of proteins onto a nitrocellulose membrane (Merck Millipore, Burlington, MA), the membrane was incubated with lectins: *Aleuria auranta* lectin (AAL) for detection of fucose structure, *Pholiota squarrosa* lectin (PhoSL) for detection of core fucose structure, *Maackia amurensis* lectin (MAM) for detection of the α2,3-linked sialic acid structure, *Sambucus sieboldiana* lectin (SSA) for detection of the α2,6-linked sialic acid structure, Concanavalin A (ConA) from *Canavalia ensiformis* for detection of the mannose structure, or *Phaseolus vulgaris* (E4-PHA) lectin for detection of the bisecting-GlcNAc structure. These lectins were obtained from the MGC Woodchem Corporation (Hiratsuka, Kanagawa, Japan). Following incubation overnight at 4℃ under shaking, the bands were visualized using a VECTASTAIN ABC Standard Kit (Vector Laboratories, Inc. Burlingame, CA) and Amersham™ ECL™ Prime Western Blotting Detection Reagents (GE Healthcare, Chicago, IL). The membranes were photographed using the ChemiDoc™ MP Imaging System (BioRad Laboratories, Hercules, CA).

**Figure legends for supplementary figures**

**Supplementary Figure S1. GDP-Fucose slightly modifies the glycan structures in A549 cells.**

Lectin blotting for *Aleuria auranta* lectin (AAL), *Pholiota squarrosa* lectin (PhoSL), *Maackia amurensis* lectin (MAM), *Sambucus sieboldiana* lectin (SSA), Concanavalin A (ConA) from *Canavalia ensiformis*, or *Phaseolus vulgaris* (E4-PHA) lectin in A549 cells following incubation with GDP-Fucose (0, 0.01, 1 mM) for 3 days. GAPDH was used as the loading control.

**Supplementary Figure S2. GDP-Fucose changes the content of nucleotide sugars in A549 cells.**

The content of nucleotide sugars analyzed in Figure 6A. The red lines indicate the cells treated with GDP-Fucose (1 mM) and the black lines indicate the cells without the treatment.
